# The cloacal, oral and faecal microbiota of the Swedish sand lizard (*Lacerta agilis)*

**DOI:** 10.64898/2026.12.18.775394

**Authors:** Charlotte Enkvist, Elin Videvall, Mats Olsson, Joshua Hufton, Alexander Hansson, María Cortázar-Chinarro, Mette Lillie

## Abstract

Host-associated microbial communities contribute to animal physiology, immunity and fitness. Understanding how microbial communities vary in natural populations is therefore important for understanding host ecology and responses to environmental change. The sand lizard (*Lacerta agilis*) is a small insectivorous lizard with a broad distribution across Eurasia including parts of the Scandinavian peninsula, where it reaches its lowest thermal tolerance. In this study, we used 16S rRNA amplicon sequencing to characterise the cloacal, faecal and oral microbial communities of 102 individuals of *L. agilis* from an experimentally admixed Swedish population and test for the effect of sex, season and body condition. Distinct microbial communities were found across sample types, in terms of overall composition and specific differentially abundant taxa. Females had higher diversity and compositionally different cloacal microbiota than males. We also found a weak seasonal effect in microbiota richness but no significant associations with body condition. Our findings uncover a highly diverse, sex-specific cloacal microbiome in a cold-adapted lizard, indicating that microbial variation across sexes and environments will be critical to incorporate into future studies of thermal adaptation and conservation under climate change.

## Introduction

Host-associated microbiota comprises diverse, dynamic communities of bacteria, fungi, viruses, and other microorganisms that colonize animals, plants, and other multicellular hosts. These communities play fundamental roles in host physiology, immunity, development, and disease susceptibility (McFall-Ngai et al. 2013; Colston and Jackson 2016). In natural populations, environmental factors including habitat alteration and loss, pollution, and climate change can affect host-associated microbial communities (Bestion et al. 2017; W. Zhang et al. 2016; Indest et al. 2018). Disruptions to microbial composition may compromise beneficial host-microbe interactions, in some cases predisposing animals to disease or physiological stress (McFall-Ngai et al. 2013). There is therefore growing interest in studying microbiota of wildlife in natural populations (Trevelline, Fontaine, et al. 2019) seeking to understand how microbial diversity and composition are shaped by host and environmental factors.

Reptiles are substantially underrepresented in wildlife microbiota studies, despite comprising 12,600 species world-wide (The Reptile Database, 2026), representing approximately 32% of all terrestrial vertebrates (Williams et al. 2026; Degregori et al. 2025). With only a few exceptions, studies of lizard microbiota have predominantly examined species inhabiting tropical (Colston 2017; Littleford-Colquhoun et al. 2019; Moeller et al. 2020; Williams et al. 2022; Bunker, Arnold, et al. 2022; Assis et al. 2023) arid (Holmes et al. 2019; Dillard et al. 2022) or Mediterranean environments (Ibáñez et al. 2021; Baldo et al. 2023; Eliades et al. 2022). This likely reflects the general distribution of reptile species. Cold-adapted species are of particular interest, however, as they provide unique opportunities to investigate climate-driven changes in host adaptability and their consequences for host-microbiota interactions.

Within individual hosts, microbial communities are expected to vary across body sites due to differences in local environmental conditions. This could include temperature, moisture, pH, oxygen availability and exposure to the external environment. These microhabitat-specific selective pressures shape the composition and function of site-associated microbiota, leading to distinct microbial assemblages on the skin, in the oral cavity, gut and cloaca - even within the same individual (Bunker, Martin, et al. 2022; McKnight et al. 2020; Jiang et al. 2025; Michalska-Madej et al. 2026). The microbial assemblages are also affected by factors such as host genetics (DeCandia et al. 2021), diet and hormonal and reproductive cycles (Antwis et al. 2019; MacLeod et al. 2022; Trevelline, MacLeod, et al. 2019) and age (Hoffbeck et al. 2025; Grapin et al. 2026). Externally, the microbiota is also influenced by seasonality, temperature and diet, which in turn can affect physiology and behaviour (Baldo et al. 2023; Dill-McFarland et al. 2014; Holmes et al. 2019; Moeller et al. 2020; Bunker, Arnold, et al. 2022).

In reptiles, the microbial assemblage of the cloaca is of particular interest because it connects the digestive and reproductive tracts, harbouring both microbes derived from the hindgut whilst also being exposed to microbes during mating (Baldo et al. 2023; Dill-McFarland et al. 2014; Bunker, Arnold, et al. 2022; White et al. 2011). Body condition, often estimated from the relationship between body mass and body length, provides a commonly used proxy for energetic reserves and general condition in ecological studies (Schulte-Hostedde et al. 2005). It remains unclear whether and how microbiota can be used as reliable indicators of health in reptilian systems, especially given that seasonality may affect body condition and therefore microbial composition and diversity, representing a key knowledge gap for interpreting microbiome data in ecological and conservation contexts (Trevelline, Fontaine, et al. 2019; Hoffbeck et al. 2023, 2025). Within these assemblages, one can distinguish between potentially transient taxa, originating from the diet or the environment, and resident or core taxa, that are found in most host individuals (Risely 2020). Core microbial communities may represent more stable and long-term host–microbe associations, enabling hosts to maintain functional resilience and adaptive capacity under environmental change (Shade et al. 2012).

The sand lizard (*Lacerta agilis*) is a small, insectivorous lacertid lizard with a broad Eurasian distribution (Bischoff 1988; Andres et al. 2014). They are oviparous and require open landscapes with suitable substrate to bury their clutches of eggs during incubation. Its northern most range stretches across southern Sweden with a small number of fragmented relict populations with lower genetic diversity at this range edge (Gullberg et al. 1998; Lillie et al. 2025). These relict populations are considered vulnerable due to low connectivity and small population size (Berglind et al. 2015). Although the genetic structure of the sand lizard is being increasingly studied (Lillie et al. 2025), the microbial communities associated with this species remain unknown. Here, we characterized the microbial diversity and community composition of Swedish sand lizards using 16S rRNA gene amplicon sequencing. We sequenced both oral, cloacal, and faecal microbiota and evaluated how these microbial communities differ in composition and diversity. Furthermore, we analysed the core microbiota of these three sample types and identified the taxa differentiating them. Finally, we investigated microbiota differences between males and females and tested how body condition and seasonality may be associated with microbiota composition and diversity.

## Materials and Methods

### Origin and sampling of the study population

Individuals were sampled from an admixed population of sand lizards located on the small island on the Swedish west coast (“Stora Keholmen”; 57°29′ N 11°56′ E). This population was established approximately 20 years ago as a result of cross-breeding individuals from a natural, inbred Swedish western coast population and individuals captured from southern Swedish populations (Lindsay et al. 2020). The resulting island population has improved hatching success compared to its ancestral inbred western coast population (Lindsay et al. 2020), as well as increase genetic diversity and heterozygosity (Bracamonte et al. 2026). In Sweden, sand lizards overwinter from approximately September until April, emerge in spring as temperatures rise, and reproduce mainly from late April to early June (Olsson et al. 2011). Male and female sand lizards from this population were captured by noose or by hand during two phases in the active breeding season: firstly, during the early season, soon after sand lizards emerged from overwintering in late May, then approximately one month later, during the peak breeding season in June. Lizards were transported to captive facilities at the Department of Biological and Environmental Sciences, University of Gothenburg.

Cloacal swab samples were collected within 12 hours of arrival by rolling the swabs approximately 5-6 times across the everted cloacal opening of the lizards. In total, we collected cloacal swabs from 102 individuals (n = 52 females, n = 50 males). Separate faecal swabs were opportunistically collected from individuals that defecated during cloacal sampling (n = 4; 2 females and 2 males). Individuals were also measured snout to vent length (SVL) and weighed at this time. We also collected oral swabs from a subset of individuals (n = 13 females and n = 12 males) during captivity, by rolling the swabs approximately four times around the oral cavity. All swabs were collected using rayon tipped MW100 sterile swabs (Medical Wire & Equipment, Corshamn, UK) and immediately stored on ice before being moved to long-term storage at -80°C. Lizards were housed in cages (500×400×350 mm) with sand substrate that was wetted to generate a gradient of available thermal environments. Room temperature was set to fluctuate daily between 15 and 20°C to simulate natural conditions. Each cage had a 40W spotlight positioned over a basking rock to allow behavioural thermoregulation. Captive individuals were provided water ad libitum and fed a captive diet of mealworms dusted with multivitamins and calcium.

### DNA extractions and library preparation

Microbial DNA was extracted from swabs using the Qiagen DNeasy PowerSoil Pro Kit (Qiagen, Hilden, Germany). Swabs were inserted and cut into Powerbead Tubes before addition of C1 lysis solution followed by cell lysis by vortexing for one hour. The subsequent extraction steps followed the manufacturer’s instructions. We amplified the 16S rRNA gene V4 region with a two-step protocol adapted from (Zha et al. 2018) using 515F (5′-GTGCCAGCMGCCGCGGTAA-3) and 806R (5’-GGACTACHVGGGTWTCTAAT-3’) primers (Caporaso et al. 2011). PCR was performed using the ThermoFisher Phusion High-fidelity (HF) DNA polymerase (ThermoFisher Scientific, Stockholm, Sweden) and run in triplicates per each sample. Triplicates were then pooled for sample purification.

The first PCR reaction was prepared in a 20 µL reaction with 1X Phusion buffer, 0.2 mM dNTPs, 0.125 µM 515F primer and 806R primer respectively, 0.2U Phusion HF polymerase, 0.6 mM bovine serum albumin (BSA) and 1 ul template DNA (Supplementary Table S1). Cloacal and faecal swabs were amplified using 30 cycles, whereas extraction controls and oral samples were amplified using 32 cycles due to lower input DNA. Thermocycling was performed on the Applied Biosystems 2720 thermal cycler (Applied Biosystems, California, USA), with an initial denaturation at 98°C for 30s, then 30-32 cycles of denaturation at 98°C for 10s, annealing at 56°C for 30s, and an extension at 72°C for 20s, before a final extension at 72°C for eight minutes. PCR product replicates were pooled for each sample, run on a 1.5% agarose gel to confirm amplification then purified using a 1.0x ratio of Agencourt AMPure XP purification beads (Beckman Coulter Inc., Brea, USA).

The second PCR reaction incorporates unique index combinations for each sample (Supplementary Table S2). This was prepared in a 30 µL reaction volume, with 0.5X Buffer HF, 0.2 mM dNTPs, 0.25 µM unique combination of F and R indexed primers (Supplementary Table S3), 0.3U Phusion Taq polymerase and 1µl of PCR template. Cloacal and faecal amplicons were amplified for 20 cycles, and extraction controls and oral samples for 25. Thermocycling was performed on the Applied Biosystems 2720 thermal cycler with an initial denaturation at 98°C for 30s, then 20-25 cycles of denaturation at 98°C for 10s, annealing at 65°C for 30s, and an extension at 72°C for 20s, before a final extension at 72°C for eight minutes. Samples were pooled and amplification confirmed on a 1.5% agarose gel.

Amplified DNA was purified using a 0.8x ratio of Agencourt AMPure XP purification beads. Concentration of purified PCR products were quantified using the Invitrogen Quant-iT PicoGreen dsDNA kit (Invitrogen, Thermo Fisher Scientific, Waltham, MA, USA) on a TECAN infinite 200 PRO spectrophotometer (TECAN, Switzerland). PCR products were pooled in equimolar amounts prior to library control using a high sensitivity DNA assay on an Agilent 2100 Bioanalyzer (Agilent Technologies). An additional bead purification with 0.8x bead ratio was used on this pool to remove any residual primer dimers, prior to sending for sequencing on an Illumina MiSeq platform (PE300) at NGI (National Genomics Institute) at SciLifeLab in Solna, Sweden. A total of 147 samples were sequenced, as well as 16 lab or extraction controls.

### Data pre-processing

All data-analyses were performed in R (v. 4.4.1) using RStudio (2024.09.0+375). Read trimming, filtering, ASV clustering and taxonomic assignment was performed in the R package DADA2 v. 1.32.0 (Callahan et al. 2016). The reads were first trimmed and filtered with maxEE=(3,3); truncQ=3, sequencing primers removed using the ‘trimLeft’ function. Forward and reverse reads were trimmed at 230 and 180 bp respectively, after determining where the per-base quality dropped below 25. Taxonomic labels were assigned using the SILVA 16S rRNA gene dataset v. 138.1 (Glöckner et al., 2017; Quast et al., 2013). The final output from DADA2 consisted of the ASV sequence table. The ASV and taxonomic table and relevant sample metadata was merged into a phyloseq object using the phyloseq R package v. 1.48.0 (McMurdie and Holmes 2013). A phylogenetic tree was generated by extracting the ASV sequences and importing them into QIIME2 v. 2026.4 (Bolyen et al. 2019) and then running the ‘align-to-tree-mafft-fasttree’ function generating a maximum-likelihood tree. The tree was then imported back into R using the package Ape v. 5.8.1 (Paradis and Schliep 2019) and merged with the phyloseq object (McMurdie and Holmes 2013).

We excluded ASVs assigned to mitochondria and chloroplasts assumed to originate from the host or contaminants. The phyloseq object was then filtered for contamination implementing the R package decontam v. 1.24.0 (Davis et al. 2018). We used a combination of prevalence and frequency methods with a threshold of 0.1. Approximately 150 ASVs were eliminated as potential contaminants. Negative controls and samples with less than 5000 reads, and three samples with ambiguous individual IDs were then removed from further analysis. The dataset was then rarefied using the phyloseq R package, at the minimum read depth of 5524 reads for all analysis based on alpha diversity. The data was also normalized to relative abundance prior to beta-diversity measures were calculated. Control samples were removed from the dataset after decontamination. After quality control and filtering, a total of n = 93 cloacal samples (43 females, 50 males), n = 4 faecal samples (2 females, 2 males), and n = 22 oral samples (12 females, 10 males) were retained.

### Statistics

Faecal samples were included for visualization and exploratory analysis but excluded from statistical tests, due to their small sample size. Oral samples (n = 25) also had corresponding cloacal samples, so we controlled for non-independence when testing for sample type differences. We only included cloacal samples for the statistical tests between sex, seasonal variation and body condition (n = 93), as oral samples were collected at a single time-point and limited in sample size. We calculated body condition as the residuals from correlating weight and SVL (Schulte-Hostedde et al. 2005). We performed sensitivity analysis by removing one extreme outlier cloacal sample, as we were concerned it might disproportionately contribute to significant- sex or sample-type differences. Excluding the outlier produced qualitatively identical results with smaller effect sizes (for details, see Supplementary Tables S4 and S5).

### Microbiota diversity

#### Sample type

Alpha diversity was estimated using the ‘estimate_richness’ function in phyloseq (McMurdie and Holmes 2013) from which we extracted Observed ASV richness and Shannon diversity for all downstream analyses. Observed ASV richness is the per-sample ASV count, whereas the Shannon diversity index accounts both for ASV richness and Evenness (the distribution of ASVs across samples) (Shannon 1948). We tested for differences in ASV richness between sample types using a generalized linear mixed model (GLMM) with a negative binomial distribution and a log link function using the glmmTMB package v. 1.1.4 (Brooks et al. 2017); with sample type as a fixed effect factor and individual as random effect factor. Shannon diversity differences between sample types was fitted with a Linear mixed model (LMM) using the lme4 package (Bates et al. 2015), with sample type as fixed effect factor and individual as a random effect factor.

#### Sex, seasonality and body condition

We tested for differences in ASV richness and Shannon diversity, separately, for sex, season and body condition and their interactions, using cloacal samples, with generalized linear models (GLMM) with a negative binomial distribution using the MASS package v. 7.3-65 (Venables and Ripley 2002). Because only one cloacal sample per individual was included, models contained only fixed effects. We initially included interactions in the model but as they did not improve model fit, were subsequently excluded (for details, see Supplementary Tables S6 and S7).

### Microbiota composition

#### Sample type

To investigate differences in community composition across sample type we performed a Permutational Multivariate Analysis of Variance (PERMANOVA) test, using the adonis2 function in the package vegan v. 2.7.3 (Oksanen et al. 2022). Analyses were conducted using centered log-ratio (CLR) and Aitchinson’s distances). To test for difference in sample type microbial composition, we included the Aitchinson’s distance as response variable, sample type as fixed effect factor and individual as a blocking factor (adonis2; ‘strata = individual’). This restricts permutations to the individual and controls for non-independence of the samples. To test for homogeneity of variance we also ran a dispersion test using ‘betadisper’ with vegan (Oksanen et al. 2022).

To visualize the compositional differences in multivariate space, we ran a Principal Component Analysis (PCA) using Euclidean distances with all sample types included (cloacal, faecal and oral samples). Finally, to investigate whether specific microbial taxa were significantly contributing to compositional differences between sample types, we ran a differential abundance analysis with the package ANCOM-BC2 (Analysis of Compositions of Microbiota with Bias Correction, Lin and Peddada 2024) on family level, with a minimum abundance threshold of 0.1 and Holm-adjusted p-values. The core microbiota was inferred as encompassing taxa with a minimum abundance of 0.1% but present in at least half of the individuals (50% prevalence).

#### Sex, seasonality and body condition

We tested for compositional differences between sexes, seasons and in association with body condition using a PERMANOVA using the adonis2 function in the vegan package (Oksanen et al. 2022). The model included Aitchinson’s distance matrix as response variable, sex, season and body condition as fixed effect factors. We also ran betadisper tests (Oksanen et al. 2022) in vegan for the categorical variables sex and season to test for homogeneity of variance. To visualize differences in composition between sexes, we performed another PCA with Euclidean distances.

## Results

After pre-processing and quality control we retained 8,192,873 reads, with a mean sequencing depth of 67,700 reads per sample, and a total of 4700 ASVs. *Actinobacteriota* constituted the largest proportion of ASVs in oral and cloacal samples (47% and 67%, respectively) followed by *Firmicutes* (17% and 26%), *Proteobacteria* (14% and 6%) and *Bacteroidota* (10% and 8%) (Fig. 1; Supp. table 1). Faecal samples were composed primarily of *Firmicutes* and *Bacteroidota* (66% and 28%) respectively), with remaining phyla only comprising about a percent of the total abundance (Fig. 1).

**Figure 1.**
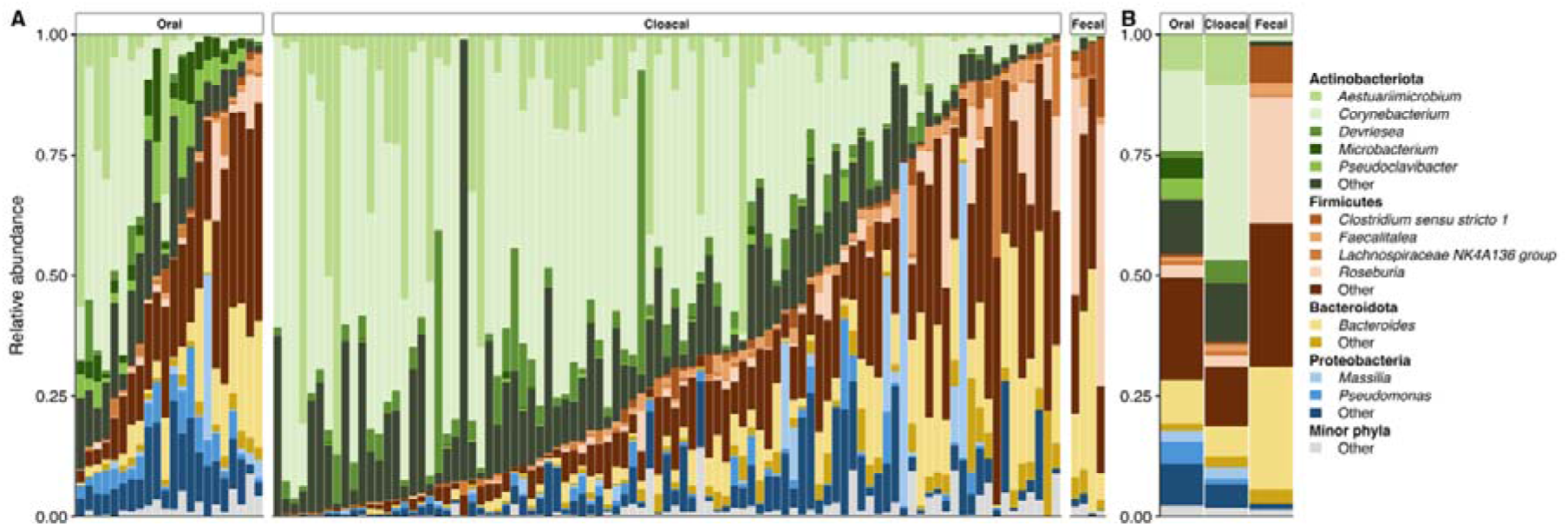
Stacked bar plot of the relative abundance of the five most abundant phyla and twelve most abundant genera in oral, cloacal and faecal microbiota of sand lizards, for **a)** per-sample and **b)** per merged samples (by sample type). Samples are ordered by phylum (in bold) with genera belonging to that genus below (in italics).

ASV richness was not significantly higher in either cloacal or oral samples (GLMM, X^2^ = 1.06, p = 0.56) (fig. 2a). Shannon diversity was however lower in cloacal compared to oral samples (LMM, SE = 0.26, z = -3.69, p = 0.001) (fig. 2b). Bacterial composition (Beta diversity) based on Aitchinson’s distance metric was statistically different between sample types (PERMANOVA, R^2^ = 0.055, F = 3.44, p = 0.001) (fig. 2c), while dispersion of variance was not (Betadisper, F = 1.5, p = 0.21). Using ANCOMBC2, we identified one bacterial family (*Sanguibacteriaceae*) and six bacterial genera (*Microbacterium, Pseudoclavibacter, Sanguibacter-Flavimobilis, Variovorax, Janthinobacterium* and *Devriesea*) as differentially abundant between sample types (fig. 2c). Oral samples were significantly enriched in the family *Sanguibacteriaceae* and further the genera *Microbacterium, Pseudoclavibacter, Sanguibacter-Flavimobilis, Variovorax and Janthinobacterium,* whilst cloacal samples were enriched for genus *Devriesea* (fig 2c), indicating significant differences in taxonomic composition between sample types (fig. 2d).

**Figure 2.**
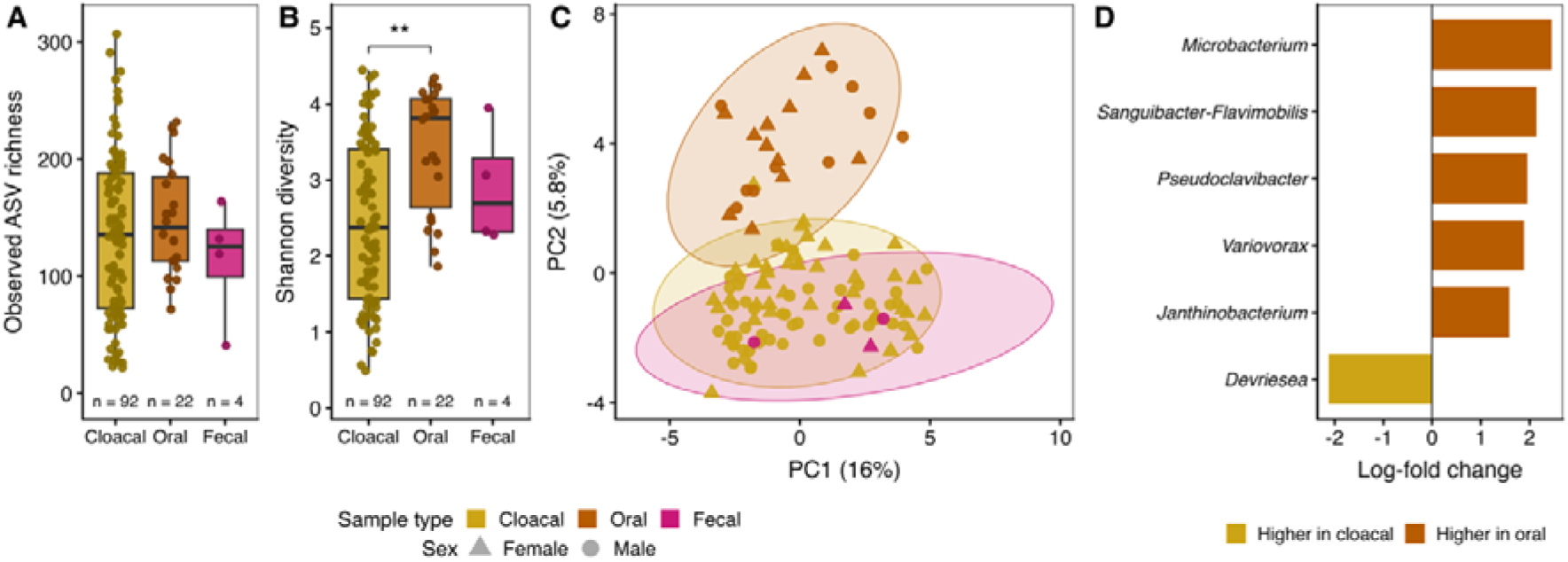
Sand lizard microbiome differences in **a)** ASV richness and **b)** Shannon diversity of oral, cloacal and faecal samples; **c)** composition visualized by a PCA using Aitchinson’s distance on sample type, and **d)** of differentially abundant (log-fold abundance) genera between oral (n = 22) and cloacal (n = 92) samples. Significance level indicated by *, * = p ≤ 0.05, ** = p ≤ 0.01, and *** = p ≤ 0.001.

The core microbiota of each sample type was determined from taxa with a minimum 50% sample prevalence and 0.1% relative abundance. *Corynebacterium* was highly prevalent in both oral and cloacal microbiota, whereas *Bacteroides* occurred consistently across all three sample types (fig 3). Additional genera contributing to the cloacal and oral core microbiota include *Roseburia, Aestuariimicrobium, Devriesea*, and members of the family *Lachnospiraceae* (fig. 3). These taxa exhibited a prevalence of approximately 90% at a relative abundance threshold of 0.1%, indicating that they are shared among the majority of sampled individuals.

**Figure 3.**
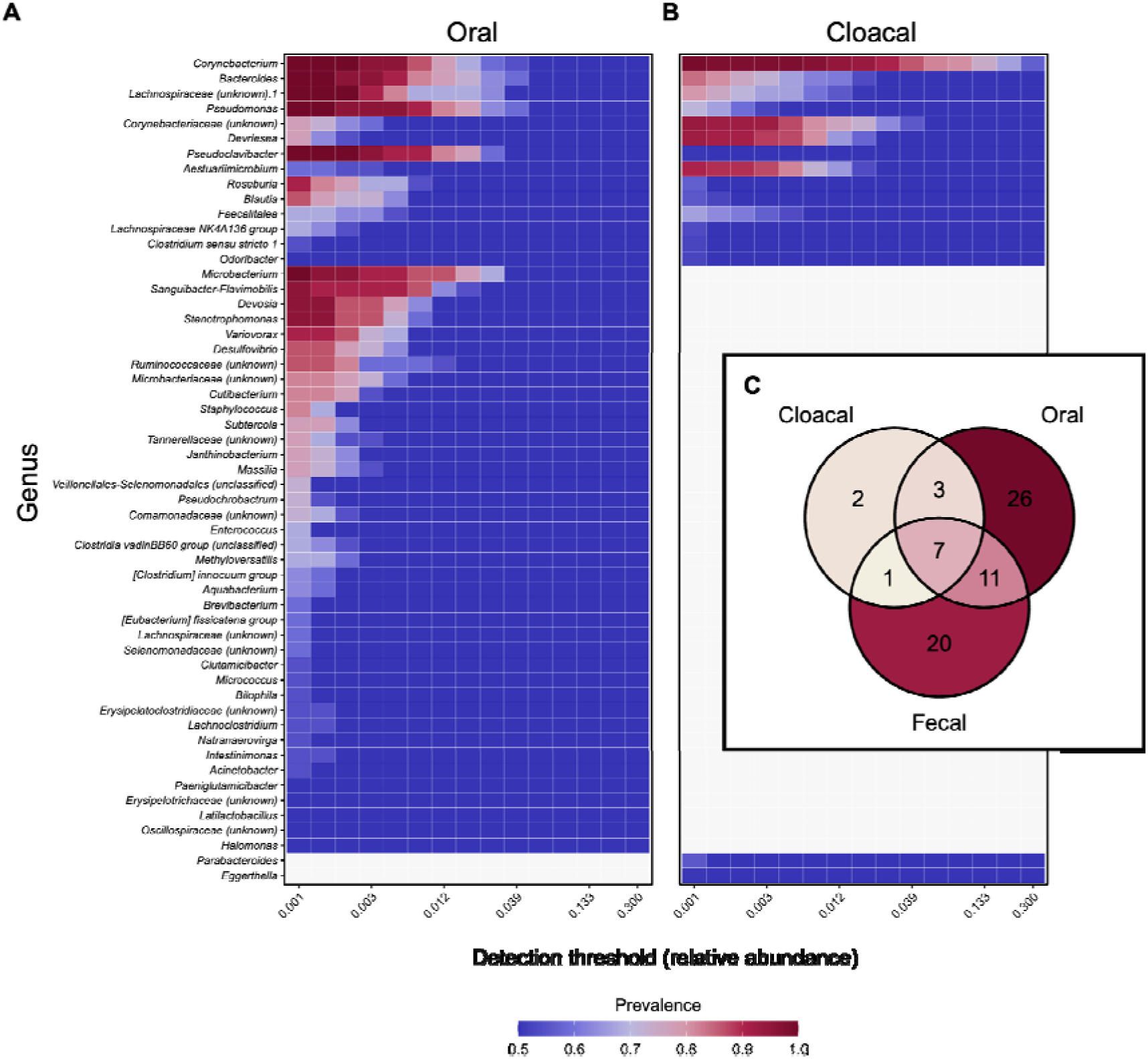
Sand lizard core microbiomes. **a)** Heatmap plot of sand lizard core microbial families in cloacal and **b)** oral samples, i.e. those at a minimum prevalence of 50% and minimum frequency of 0.1%. ASVs unassigned at the genus-level are indicated with their family + (unknown). The detection threshold indicates how abundant a genus is at that level of prevalence. **c)** Venn diagram of shared and unique core ASVs between cloacal, oral and faecal samples.

Female cloacal microbiota showed significantly higher observed richness (GLM, SE = 0.10, z = −2.97, p = 0.003) and Shannon diversity (LM, F = 12.4. p < 0.001) than males (fig 4a-b). Microbial composition was also significantly different between males and females based on Aitchinson’s distance metric (PERMANOVA, R^2^ = 0.02, F = 1.92, p = 0.021) (fig. c). Betadisper test showed that females had a higher sample dispersion than males (F = 17.2, p < 0.001).

**Figure 4.**
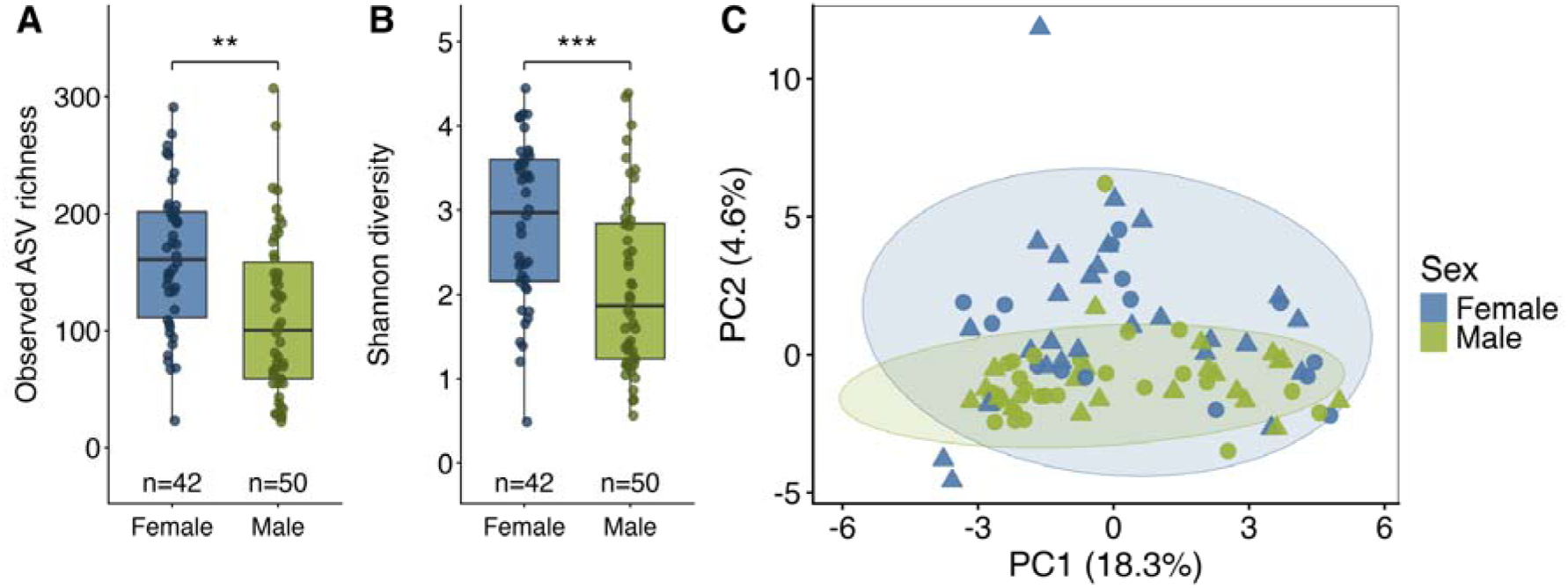
Sex differences in sand lizard cloacal microbiomes, **a)** ASV Observed richness **b)** Shannon diversity, plotted as **c)** an ordination using CLR distances. All figures are coloured according to sex: females shown in blue and males in green. Significance level indicated by *, * = p ≤ 0.05, ** = p ≤ 0.01, and *** = p ≤ 0.001.

We found higher ASV richness in the cloacal microbiota later in the season compared to early season (GLM, SE = 0.10, z = 2.58, p = 0.01) (fig. 5a) and this effect seemed to stem from higher microbiota richness in males later in the season (fig. 5a). There was however no seasonal difference in the Shannon diversity index (LM, F = 0.86, p = 0.36) (fig. 5b). Although we found no main effect of body condition, we did observe males trending towards a weak positive association of ASV richness and body condition (GLM, SE = 0.04, z = 1.8, p = 0.075) (fig. 5b). Shannon diversity was not associated to body condition (LM, F = 1.14, p = 0.28) (fig. 5d). We also found no compositional difference in cloacal microbiota between the seasons (PERMANOVA, R^2^ = 0.014, F = 1.3, p = 0.14) nor was it associated with body condition (PERMANOVA, R^2^ = 0.012, F = 1.17, p = 0.2). We did however observe a significant interaction between sex and season in the cloacal microbiota (PERMANOVA, R^2^ = 0.017, F = 1.59, p = 0.042). Mid-season samples had a higher dispersion of variance compared to early season (Betadisper, F = 9.2, p = 0.003).

**Figure 5.**
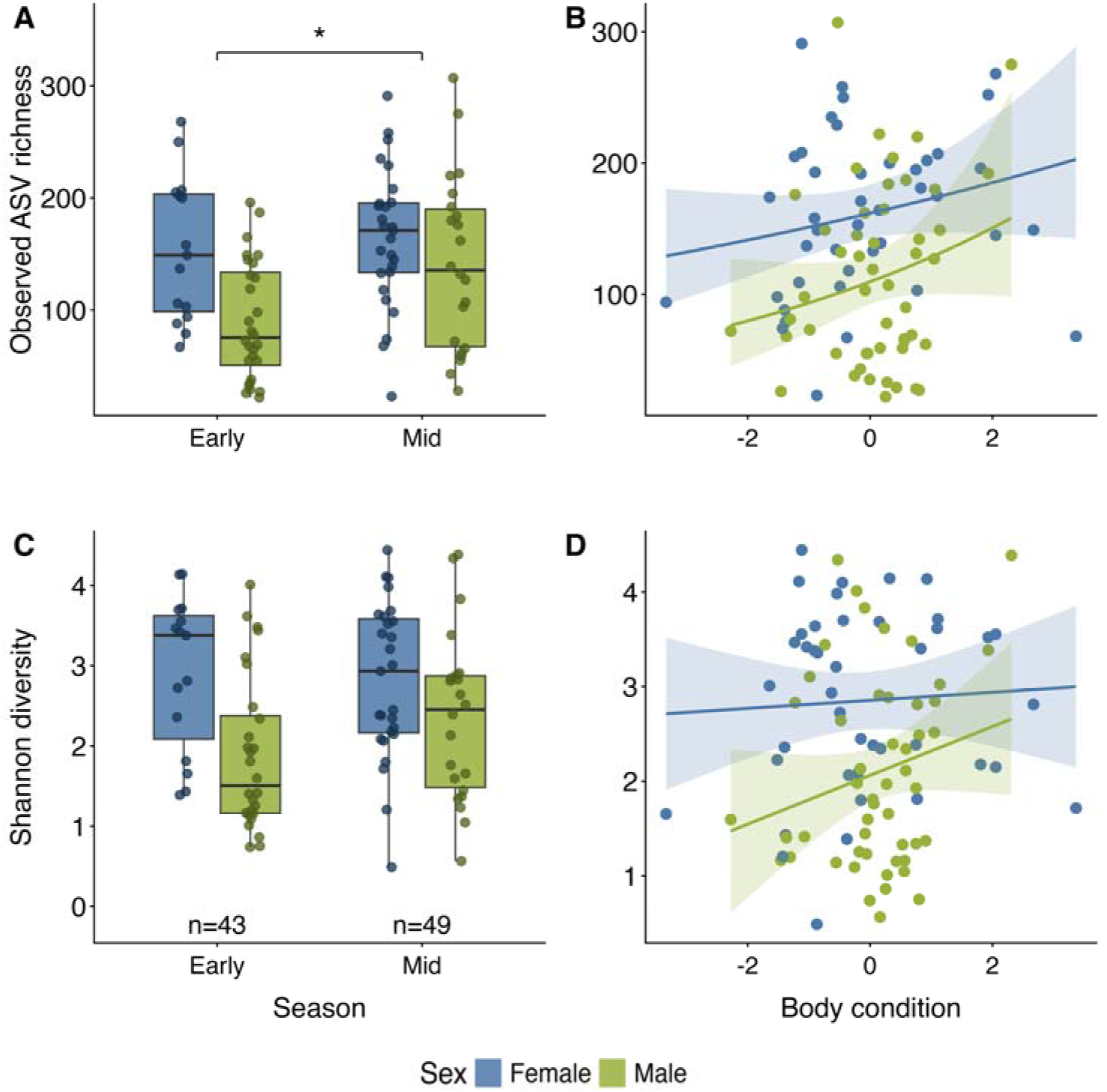
Sand lizard cloacal microbiome differences in **a)** ASV richness between early- and mid-breeding season (i.e. sampled late May – mid June), **b)** generalized mixed linear model showing associations between body condition and ASV richness and **c)** Shannon diversity between early- and mid-season and **d)** linear model of body condition and Shannon diversity. All figures are colored according to sex: females shown in blue and males in green. Significance level indicated by *, * = p ≤ 0.05, ** = p ≤ 0.01, and *** = p ≤ 0.001.

## Discussion

Here, we report the characterisation of the cloacal, faecal and oral microbiota in a Swedish population of sand lizards by 16S rRNA gene amplicon sequencing. Although sample type explained only a modest proportion of the total variation of community composition (R² ≈ 5%), sample type differences were highly consistent across alpha diversity, microbiota composition and differential abundance analyses. We also detected differences in the cloacal microbiota between males and females in both alpha-diversity metrics and compositionally, whereas seasonal and body-condition effects were generally weak or absent.

We observed substantial inter-individual variation in microbiota composition, but broad patterns in taxonomic composition were consistently associated with sample type. Cloacal samples were dominated by the phyla *Actinobacteria* and *Firmicutes*, while faecal samples were composed primarily of *Firmicutes* and *Bacteroidota*. Despite the low sample size for faecal samples, this does reflect the most commonly reported dominant phyla in the reptile gut microbiota (Williams et al. 2026; Hoffbeck et al. 2023). Indeed, in another *L. agilis* population in Poland, the phyla *Firmicutes, Campylobacterota, Bacteriodota* and *Proteobacteria* were most abundant (Michalska-Madej et al. 2026). Oral samples were dominated by *Actinobacteria*, *Firmicutes*, and *Proteobacteria*. Despite the limited number of studies on lizard oral microbiota, available studies generally identify *Actinobacteria*, *Firmicutes*, and *Proteobacteria* as dominant phyla, although their relative abundances vary (Hyde et al. 2016; Tian et al. 2022a). Our findings are therefore broadly consistent with these patterns and provide one of the first descriptions of the oral microbiota in this species.

We found that several genera were shared across all three sample types, including *Corynebacterium*, *Aestuariimicrobium*, *Bacteroides*, *Roseburia*, and *Faecalitalea*, although their relative abundances differed markedly among sample types. The core microbiota itself was also highly sample-type specific, with oral samples containing the most unique core ASVs with 26 (belonging to genera *Massilia, Cutibacterium, Lachnospiraceae, Desulfovibrio, Natranaerovirga, Devosia,* and *Blautia*), faecal samples having 20 unique ASVs (assigned to genera *Zymophilus, Hafnia-Obesumbacterium, Clostridium sensu stricto 1, Bacteroides, Lachnoclostridium*, *Odoribacter* and species *Bacteroides.finegoldii*) and cloacal samples only having two (genera *Corynebacterium* and *Faecalitalea)*, with most of the cloacal core ASVs being shared with either oral or faecal samples. The differentially abundant taxa identified using ANCOM-BC2 further support these differences in community composition. Oral samples were significantly enriched for taxa within the family Sanguibacteraceae, including the genera *Microbacterium*, *Pseudoclavibacter*, and *Sanguibacter–Flavimobilis*, as well as *Variovorax* and *Janthinobacterium*. In contrast, cloacal samples were significantly enriched for *Devriesea*. Note that due to the limited sample size, we were unable to test for differentially abundant taxa between cloacal and faecal samples. Distinct oral and gut microbial communities have been reported in a range of reptile species supporting the view that distinct host microenvironments select for different bacterial assemblages, as seen in the splendid japalure (*Japalura sensu lato*) (Tian et al. 2022b), water monitor lizards (*Varanus salvator*) (Du et al. 2022), and captive Komodo dragons (*Varanus komodoensis*) (Hyde et al. 2016), northern map turtles (*Graptemys geographica*) (Christoph and Kimble 2026) and some species of snakes (Smith et al. 2021; Hu et al. 2024). While northern map turtles harbour a more diverse cloacal than oral microbiota (Christoph and Kimble 2026), captive Komodo dragons have higher oral microbiota richness than faecal microbiota (Hyde et al. 2016), suggesting that the direction of these differences varies across species. Studies comparing lizard cloacal and faecal microbiomes report variable patterns in both diversity and community composition (Hernández et al. 2022; Bunker, Martin, et al. 2022; Kohl et al. 2017). This variation may reflect species-specific differences in microbiome structure, as well as methodological differences in sample collection and processing. For instance, it is possible a portion of the cloacal community actually is derived from faecal contamination, depending on how recently defecation occurred (Bunker, Martin, et al. 2022).

Differences in microbial composition among sample types may partly reflect differences in the conditions under which samples were collected. Cloacal samples were collected shortly after capture, whereas oral samples were collected after a period in captivity (between 24 and 41 days), during which individuals were maintained under standardized husbandry conditions in glass terraria with sand substrate and fed a captive diet of mealworms (described in (Hansson et al. 2023). Captivity and associated dietary changes have been shown to alter reptile microbiota, often affecting both microbial diversity and community composition (Zhou et al. 2020; Wang et al. 2024). In Mediterranean loggerhead sea turtles (*Caretta caretta*), for example, oral microbial community composition was more responsive to rehabilitation-associated environmental change than the cloacal, indicating that oral bacterial communities may be particularly susceptible to captivity effects (Filek et al. 2021). Significant differences in oral microbiota diversity and composition have also been reported between captive-bred and wild monitor lizards (Du et al. 2022). Consequently, some of the differences observed between oral and cloacal microbiota in *L. agilis* may reflect captivity-related changes rather than body-site effects alone. Future studies that sample both body sites immediately upon capture, and again following captivity, would help quantify the extent to which short-term husbandry influences microbial community structure.

A defining characteristic of the cloacal microbiome was the high abundance and prevalence of *Corynebacterium* (phylum: *Actinobacteriota*) across individuals. Although members of this genus have been detected in reptile microbiota, its high relative abundance in *L. agilis* cloacal samples is somewhat unusual, as it is typically associated with skin microbiota. A reptile-wide meta-analysis encompassing 91 reptile species identified *Bacteroidota*, *Firmicutes/Bacillota* and *Proteobacteria/Pseudomonadota* as the predominant bacterial phyla across reptilian gut-associated microbiomes, with *Actinobacteriota* representing a comparatively minor component of most communities (Hoffbeck et al. 2023). Further, *Actinobacteriota* were not reported among the dominant phyla in cloacal or skin microbiomes in *L. agilis* from Poland, where microbial communities were instead characterized by *Firmicutes/Bacillota*, *Campylobacterota*, *Proteobacteria/Pseudomonadota* and *Bacteroidota* (Michalska-Madej et al. 2026). Significant geographic variation in microbiota composition is likely, given the large geographic isolation of Polish and Swedish populations, as well as their unique evolutionary histories and environmental conditions. Geographically separated populations of two species of freshwater turtles in Australia, for example, differed markedly in both diversity and taxonomic composition of cloacal microbiota (Scheelings et al. 2024). Despite their generally comparatively low prevalence, members of the *Actinobacteriota* are detected in lizard-associated microbial communities, such as in the oral microbiota of *Japalura* spp. (Tian et al. 2022b) and oral and skin microbiomes of Komodo dragons (Hyde et al. 2016). The marked dominance of *Actinobacteriota*, particularly *Corynebacterium*, may represent a distinctive feature of the cloacal microbiome of this northern Swedish sand lizard population, reflecting geographic, environmental or dietary differences among populations.

We detected significant sex differences in the cloacal microbiota of *L. agilis*, with females exhibiting higher ASV richness and Shannon diversity, as well as a distinct community composition relative to males. This pattern is interesting given the pronounced sexual dimorphism in colouration, behaviour, body size, and reproductive investment in *L. agilis* (Anderholm et al. 2004; Olsson 1993; Lindsay et al. 2023; Olsson 1994). Sex differences in reptile microbiota have been reported in several lizards, although the magnitude and direction of these effects appear variable across species (Kohl et al. 2017; Bunker, Arnold, et al. 2022; Baldo et al. 2023). For example, in the striped plateau lizard (*Sceloporus virgatus*), females also exhibited higher cloacal microbial richness and diversity than males, accompanied by significant differences in cloacal community composition (Bunker, Arnold, et al. 2022). In contrast, the study of *L. agilis* from Poland detected sex-specific differences in cloaca-associated bacterial taxa but found no significant differences in overall microbial diversity between males and females, despite a non-significant trend towards higher diversity in males (Michalska-Madej et al. 2026). Variation in microbiota communities between sexes may reflect differences in reproductive mode, ecology, behaviour, or sex-specific exposure to environmental microbes, although the relative importance of these potential drivers remains poorly understood (Bunker and Weiss 2022; L. Zhang et al. 2022; Williams et al. 2026). Females often have a larger snout-to-vent length than males in *L. agilis*, which could allow a larger digestive tract volume (correlated to over-all larger body size) associated with higher community richness (Godon et al. 2016). The higher diversity observed in females could also reflect the greater selective pressure to maintain reproductive tract health during the breeding season, with potential importance for offspring fitness (Trevelline et al. 2018). In oviparous reptiles, components of the female cloacal microbiome may provide protection against egg-associated fungal pathogens and may be maintained through forms of maternal microbial transmission (Kohl et al. 2017; Bunker, Martin, et al. 2022). Higher microbial diversity in female *L. agilis* may therefore reflect sex-specific selection on microbial communities associated with reproduction, although functional studies will be required to test this hypothesis.

We observed a significant increase in cloacal microbiota richness as the breeding season progressed, indicating that bacterial diversity is not static during the active period of *L. agilis*. Cloacal microbiota composition, in contrast, did not vary significantly across seasons although season interacted significantly with sex. In Sweden, *L. agilis* overwinter (brumate) for approximately six months of the year (variable due to age and climatic conditions; (Berglind et al. 2013), which could substantially restructure its microbiota. Seasonal microbiota dynamics have been explored only sparsely in reptiles, although some seasonal effects have been reported in lizards and other vertebrates, often in relation to diet or environmental change (Kohl et al. 2017; Alemany et al. 2023). We did not detect a significant relationship between body condition and ASV richness in either sex, although males showed a trend towards a positive association. This pattern should be interpreted cautiously and requires confirmation with larger sample sizes. As seasonality was not a primary focus of the present study, stronger inference would require an explicitly longitudinal study, with sampling shortly after hibernation and at multiple points throughout the active season. Future studies should therefore account for seasonal variation when assessing reptile microbiota dynamics.

In conclusion, we provide one of the first characterisations of the oral, cloacal and faecal microbiota of *L. agilis*, and the first from a Swedish population. Distinct microbial communities were associated with different body sites, supporting the view that oral, cloacal and gut-associated habitats represent unique microbial niches within individual hosts. We also identified pronounced sex differences in cloacal microbiota diversity and composition, with females harbouring more diverse microbial communities than males. A notable feature of the Swedish population was the dominance of *Actinobacteriota*, particularly *Corynebacterium*, a pattern that differs from both previously studied *L. agilis* populations and broader reptile microbiome surveys. Together, these findings highlight substantial spatial, demographic and potentially geographic structuring of microbial communities in a cold-adapted reptile. Future studies integrating microbiome, physiological and population-genomic approaches across the species’ distribution will provide valuable insight into the role of microbial communities in adaptation and conservation.

## Data accessibility

Amplicon sequencing data is available via European nucleotide archive, ENA (Study accession: PRJEB130805).

## Acknowledgments

The authors thank Professor Erik Wapstra (University of Tasmania) and Jenni Steffens for their assistance with fieldwork and the collection of samples used in this study. We also thank Gunilla Engström for laboratory support. The authors acknowledge support from the National Genomics Infrastructure in Stockholm funded by Science for Life Laboratory, the Knut and Alice Wallenberg Foundation and the Swedish Research Council, and NAISS for assistance with massively parallel sequencing and access to the UPPMAX computational infrastructure. Data handling and computations were enabled by resources provided by the National Academic Infrastructure for Supercomputing in Sweden (NAISS) at UPPMAX, funded by the Swedish Research Council through grant agreement no. 2022-06725.

## Ethics

This research was conducted at the University of Gothenburg under a scientific research permit (ldnr. 002826, Dnr. 5.8.18-06493/2020) issued by the Animal Ethics Committee at the University of Gothenburg, Sweden.

