## Supplementary Materials for "The cloacal, oral and faecal microbiota of the Swedish sand lizard (*Lacerta agilis)*"

**for**

**Supplementary Table S1.** Table of reagent volumes in PCR step 1

| **Reagent** | **Per reaction (20 µl)** |
| --- | --- |
| Ultrapure H_2_0 | 13.3 |
| Phusion H-F buffer | 4.0 |
| BSA (Bovine serum albumin) | 0.6 |
| dNTPs | 0.4 |
| 515F primer | 0.25 |
| 806R primer | 0.25 |
| DNA polymerase (Phusion taq) | 0.2 |
| Total volume | 19 |

**Supplementary Table S2.** Table of reagent volumes in PCR step 2

| **Reagent** | **Per reaction (20 µl)** |
| --- | --- |
| Ultrapure H_2_0 | 23.6 |
| Phusion H-F buffer | 3.0 |
| dNTPs | 0.6 |
| 515F primer | 0.75 |
| 806R primer | 0.75 |
| DNA polymerase (Phusion taq) | 0.3 |
| Total volume | 29 |

**Supplementary Table S3.** Table of Illumina Nextera indexing sequences and Illumina 2-step primer sequences used in this study

| **Illumina Index** | **Barcode** | **i7 sequence** |
| --- | --- | --- |
| **705** | GGACTCCT | CAAGCAGAAGACGGCATACGAGATGGACTCCTGTGACTGGAGTTCAGACGTGTGCTCTTCCGATCT |
| **706** | TAGGCATG | CAAGCAGAAGACGGCATACGAGATTAGGCATGGTGACTGGAGTTCAGACGTGTGCTCTTCCGATCT |
| **707** | CTCTCTAC | CAAGCAGAAGACGGCATACGAGATCTCTCTACGTGACTGGAGTTCAGACGTGTGCTCTTCCGATCT |
| **708** | CAGAGAGG | CAAGCAGAAGACGGCATACGAGATCAGAGAGGGTGACTGGAGTTCAGACGTGTGCTCTTCCGATCT |
| **709** | GCTACGCT | CAAGCAGAAGACGGCATACGAGATGCTACGCTGTGACTGGAGTTCAGACGTGTGCTCTTCCGATCT |
| **711** | AAGAGGCA | CAAGCAGAAGACGGCATACGAGATAAGAGGCAGTGACTGGAGTTCAGACGTGTGCTCTTCCGATCT |
| **712** | GTAGAGGA | CAAGCAGAAGACGGCATACGAGATGTAGAGGAGTGACTGGAGTTCAGACGTGTGCTCTTCCGATCT |
| **704** | TCCTGAGC | CAAGCAGAAGACGGCATACGAGATTCCTGAGCGTGACTGGAGTTCAGACGTGTGCTCTTCCGATCT |
| **733** | CTTATACC | CAAGCAGAAGACGGCATACGAGATCTTATACCGTGACTGGAGTTCAGACGTGTGCTCTTCCGATCT |
| **735** | TCTAGCTG | CAAGCAGAAGACGGCATACGAGATTCTAGCTGGTGACTGGAGTTCAGACGTGTGCTCTTCCGATCT |
| **736** | CCATAGCA | CAAGCAGAAGACGGCATACGAGATCCATAGCAGTGACTGGAGTTCAGACGTGTGCTCTTCCGATCT |
| **738** | GGTATAGC | CAAGCAGAAGACGGCATACGAGATGGTATAGCGTGACTGGAGTTCAGACGTGTGCTCTTCCGATCT |
| **739** | GGTTATGC | CAAGCAGAAGACGGCATACGAGATGGTTATGCGTGACTGGAGTTCAGACGTGTGCTCTTCCGATCT |
| **740** | TAGGCAAG | CAAGCAGAAGACGGCATACGAGATTAGGCAAGGTGACTGGAGTTCAGACGTGTGCTCTTCCGATCT |
| **741** | TTGTCCAT | CAAGCAGAAGACGGCATACGAGATTTGTCCATGTGACTGGAGTTCAGACGTGTGCTCTTCCGATCT |
| **743** | TCTAGGCA | CAAGCAGAAGACGGCATACGAGATTCTAGGCAGTGACTGGAGTTCAGACGTGTGCTCTTCCGATCT |
| **701** | TCGCCTTA | CAAGCAGAAGACGGCATACGAGATTCGCCTTAGTGACTGGAGTTCAGACGTGTGCTCTTCCGATCT |
| **702** | CTAGTACG | CAAGCAGAAGACGGCATACGAGATCTAGTACGGTGACTGGAGTTCAGACGTGTGCTCTTCCGATCT |
| **703** | AGGCAGAA | CAAGCAGAAGACGGCATACGAGATAGGCAGAAGTGACTGGAGTTCAGACGTGTGCTCTTCCGATCT |
|  |  | **i5 sequence** |
| **521** | CTTGCTTT | AATGATACGGCGACCACCGAGATCTACACCTTGCTTTACACTCTTTCCCTACACGACG |
| **522** | GGCTTCAA | AATGATACGGCGACCACCGAGATCTACACGGCTTCAAACACTCTTTCCCTACACGACG |
| **523** | AATCGGCA | AATGATACGGCGACCACCGAGATCTACACAATCGGCAACACTCTTTCCCTACACGACG |
| **524** | GGTTCAAA | AATGATACGGCGACCACCGAGATCTACACGGTTCAAAACACTCTTTCCCTACACGACG |
| **525** | ACTTCGAC | AATGATACGGCGACCACCGAGATCTACACACTTCGACACACTCTTTCCCTACACGACG |
| **526** | TGACTTGC | AATGATACGGCGACCACCGAGATCTACACTGACTTGCACACTCTTTCCCTACACGACG |
| **527** | TAGGACCT | AATGATACGGCGACCACCGAGATCTACACTAGGACCTACACTCTTTCCCTACACGACG |
| **528** | GGAGACTT | AATGATACGGCGACCACCGAGATCTACACGGAGACTTACACTCTTTCCCTACACGACG |

**Supplementary Table S4.** Alpha diversity difference in sample type

| GLMM (negative binomial): Observed ~ Sample_type + (1 \| Indv_ID) | | | | |
| --- | --- | --- | --- | --- |
|  | Estimate | Std. Error | z value | Pr(>\|z\|) |
| Buccal:Cloacal | -0.056 | 0.132 | -0.43 | 0.668 |
| Buccal:Fecal | -0.30 | 0.327 | -0.92 | 0.357 |
| GLMM (gaussian): Shannon ~ Sample_type + (1 \| Indv_ID) | | | | |
|  | Estimate | Std. Error | z value | Pr(>\|z\|) |
| Buccal:Cloacal | -0.93 | 0.26 | -3.58 | 0.0003 ** |
| Buccal:Fecal | -0.53 | 0.58 | -0.915 | 0.36 |

**Supplementary Table S5.** Alpha diversity difference in sample type without outlier sample ID 1075 / F434

| GLMM (negative binomial): Observed ~ Sample_type + (1 \| Indv_ID) | | | | |
| --- | --- | --- | --- | --- |
|  | Estimate | Std. Error | z value | Pr(>\|z\|) |
| Buccal:Cloacal | -0.09 | 0.125 | -0.77 | 0.443 |
| Buccal:Fecal | -0.26 | 0.28 | -0.92 | 0.36 |
| GLMM (gaussian): Shannon ~ Sample_type + (1 \| Indv_ID) | | | | |
|  | Estimate | Std. Error | z value | Pr(>\|z\|) |
| Buccal:Cloacal | -0.96 | 0.26 | -3.69 | 0.00022 ** |
| Buccal:Fecal | -0.50 | 0.55 | -0.923 | 0.356 |

**Supplementary table S6.** Alpha diversity of body condition, sex and season in cloacal samples

| GLMM (negative binomial): Observed ~ Body condition * Sex * Season | | | | |
| --- | --- | --- | --- | --- |
|  | Estimate | Std. Error | z value | Pr(>\|z\|) |
| Sex | -0.50 | 0.133 | -2.95 | 0.0031 ** |
| Season | 0.155 | 0.169 | 0.92 | 0.353 |
| Body condition | 0.116 | 0.17 | 1.32 | 0.174 |
| Sex:Season | 0.27 | 0.09 | 1.18 | 0.23 |
| Sex:Body condition | -0.05 | 0.23 | -0.32 | 0.74 |
| Season:Body cindition | -0.18 | 0.16 | -1.54 | 0.12 |
| Sex:Season:Body condition | 0.24 | 0.21 | 1.098 | 0.27 |
| ANOVA: Shannon ~ Body condition * Sex * Season | | | | |
|  | Sum Sq | Mean Sq | F value | Pr(>\|F\|) |
| Sex | 13.08 | 12.157 | 13.35 | 0.0004 *** |
| Season | 1.04 | 0.905 | 1.067 | 0.304 |
| Body condition | 0.91 | 1.12 | 0.927 | 0.33 |
| Sex:Season | 0.82 | 0.972 | 0.841 | 0.36 |
| Sex:Body condition | 0.98 | 0.84 | 1.0 | 0.32 |
| Season:Body cindition | 1.24 | 1.05 | 1.27 | 0.26 |
| Sex:Season:Body condition | 1.12 | 1.004 | 1.14 | 0.28 |
| Residuals: | 87.16 | 0.979 |  |  |

**Supplementary Table S7.** Alpha diversity of body condition, sex and season in cloacal samples without outlier sample ID 1075 / F43

| GLMM (negative binomial): Observed ~ Body condition * Sex * Season | | | | |
| --- | --- | --- | --- | --- |
|  | Estimate | Std. Error | z value | Pr(>\|z\|) |
| Sex | -0.50 | 0.161 | -3.1 | 0.00193 ** |
| Season | 0.07 | 0.16 | 0.491 | 0.62 |
| Body condition | 0.116 | 0.08 | 1.394 | 0.163 |
| Sex:Season | 0.348 | 0.218 | 1.598 | 0.11 |
| Sex:Body condition | -0.05 | 0.15 | -0.345 | 0.73 |
| Season:Body cindition | -0.10 | 0.114 | -0.908 | 0.36 |
| Sex:Season:Body condition | 0.156 | 0.20 | 0.759 | 0.45 |
| ANOVA: Shannon ~ Body condition * Sex * Season | | | | |
|  | Sum Sq | Mean Sq | F value | Pr(>\|F\|) |
| Sex | 12.16 | 12.157 | 12.379 | 0.0007 *** |
| Season | 0.9 | 0.905 | 0.921 | 0.339 |
| Body condition | 1.12 | 1.12 | 1.14 | 0.288 |
| Sex:Season | 0.97 | 0.972 | 0.990 | 0.322 |
| Sex:Body condition | 0.84 | 0.84 | 0.857 | 0.357 |
| Season:Body cindition | 1.05 | 1.05 | 1.066 | 0.30 |
| Sex:Season:Body condition | 1.00 | 1.004 | 1.022 | 0.314 |
| Residuals: | 86.42 | 0.982 |  |  |
